# Hepatocyte NMD restrains inflammation and is impaired in alcohol-associated hepatitis

**DOI:** 10.64898/2026.11.25.769153

**Authors:** Marcos E. Jaso-Vera, Shohei Takaoka, Brandon J. Peiffer, Zhaoli Sun, Xiangbo Ruan

**Author notes:** Marcos E. Jaso-Vera and Shohei Takaoka contributed equally to this work and share first authorship. **Corresponding:** Xiangbo Ruan, Ph.D., Assistant Professor of Medicine, The Johns Hopkins University School of Medicine Division of Endocrinology, Diabetes and Metabolism, Johns Hopkins All Children’s Hospital, Institute for Fundamental Biomedical Research 600 Fifth Street S., St. Petersburg, FL 33701.

## Abstract

Nonsense-mediated mRNA decay (NMD) limits the abundance of transcripts containing premature termination codons (PTCs) and regulates other endogenous mRNAs. How distinct transcripts respond to reduced NMD capacity in liver disease remains poorly understood. Here, we found that hepatic UPF1 and UPF2 protein abundance was markedly reduced in human alcohol-associated hepatitis. Hepatocyte-specific *Upf2* deletion in mice caused liver injury, cell death, and macrophage accumulation, with innate immune gene induction evident by day 11. Integrated intron–exon RNA-seq analysis identified 259 protein-coding candidate NMD-regulated genes, including genes involved in inflammation, stress responses, and metabolism. Canonical NMD substrates, including the PTC-containing isoforms of *Tra2b*, *Hnrnpl*, and *Ptbp2*, accumulated markedly following hepatocyte-specific *Upf2* deletion. In contrast, partial *Upf2* knockdown in primary mouse hepatocytes induced NMD-targeted inflammatory genes, including *Ccl2*, *Ccl7*, *Icam1*, and *Ifit2* while producing only modest changes in the examined PTC-containing isoforms. Human alcohol-associated hepatitis livers likewise exhibited increased *CCL2*, *ICAM1*, and *IFIT2* expression, accompanied by modest and variable changes in these canonical NMD substrates. These findings support differential transcript responsiveness to reduced NMD capacity and indicate that selected PTC-containing substrates may incompletely reflect its effects on endogenous gene regulation. Together, our results identify hepatocyte NMD as a restraint on inflammatory gene expression and suggest that its suppression may contribute to hepatic inflammation in alcohol-associated hepatitis.

## INTRODUCTION

Nonsense-mediated mRNA decay (NMD) is a conserved, translation-dependent pathway that couples RNA quality control to post-transcriptional gene regulation^1, 2^. It targets transcripts containing premature termination codons (PTCs), including isoforms generated by regulated alternative splicing^3, 4^. NMD can also regulate endogenous mRNAs without an annotated PTC in their main coding sequence^2, 5^. Features such as upstream open reading frames, long 3′ untranslated regions, and exon junctions downstream of termination codons can influence NMD susceptibility in a transcript-dependent manner^6, 7^. Through these activities, NMD contributes to both transcriptome integrity and the regulation of endogenous gene expression.

Genetic studies have established that NMD is essential for liver development and homeostasis. UPF2 deficiency disrupts liver development and adult liver function and compromises hepatocyte proliferation following partial hepatectomy^8^. These findings demonstrate the importance of intact NMD machinery in the liver, but the consequences of more limited reductions in NMD capacity remain less clear. This distinction is relevant to disease, where expression or activity of NMD factors may be suppressed rather than completely eliminated. NMD can also be inhibited by cellular stress^2, 9, 10^, raising the possibility that disease-associated changes in the hepatic environment alter NMD-dependent gene regulation. Whether partial impairment of hepatocyte NMD alters inflammatory gene expression and contributes to liver disease remains poorly understood.

Alcohol-associated hepatitis is a severe form of alcohol-associated liver disease characterized by hepatocellular injury and substantial inflammatory activation^11, 12^. Hepatocytes can contribute to the inflammatory environment by expressing factors that influence immune cell recruitment and interactions within the liver. These include CCL2, a mediator of monocyte recruitment, and ICAM1, an adhesion molecule involved in leukocyte interactions^13–15^. The abundance of inflammatory mRNAs is determined not only by their transcription but also by their degradation. Reduced NMD capacity could therefore contribute to aberrant inflammatory gene expression by altering the abundance of selected physiological transcripts. Whether NMD is suppressed in human alcohol-associated hepatitis, and whether such suppression is associated with inflammatory gene dysregulation, remains unclear.

Here, we examined UPF1 and UPF2, two core components of the NMD machinery, and found that their hepatic protein abundance was markedly reduced in human alcohol-associated hepatitis. Hepatocyte-specific *Upf2* deletion in mice caused transient liver injury and early induction of innate immune genes. Intron–exon RNA-seq analysis prioritized candidate NMD-regulated genes, including *Ccl2* and *Icam1*, and isoform-specific assays confirmed accumulation of established PTC-containing NMD substrates after deletion. Partial *Upf2* knockdown in primary hepatocytes increased selected inflammatory transcripts, with smaller changes in the PTC-containing substrates examined. Human alcohol-associated hepatitis livers likewise showed increased *CCL2* and *ICAM1* expression and a variable upward trend in *IFIT2*, alongside modest and variable changes in the examined PTC-containing isoforms. These findings suggest that reduced NMD capacity may contribute to inflammatory gene dysregulation in alcohol-associated hepatitis.

## MATERIALS AND METHODS

### Human liver specimens

Human liver tissues were obtained from five female healthy donors and five female patients with alcoholic hepatitis at Johns Hopkins University Hospital. Specimens were collected from the right hepatic lobe of explanted livers immediately following explantation or obtained by biopsy from donor livers. All participants provided written informed consent, and the study was approved by the Johns Hopkins Institutional Review Board (IRB00107893).

### Mice with hepatocyte specific knockout of Upf2

Upf2 floxed mice were described previously^8^. 8-12 weeks old *Upf2* floxed mice received AAV8-TBG-Cre to induce hepatocyte-specific deletion or AAV8-CMV-EGFP as a control at the dose of 2 x 10^11^ GC/mouse. Mice were examined 11, 21, or 112 days after AAV administration. Deletion was assessed by RT-qPCR using primers targeting the floxed exons and by immunoblotting for full-length and truncated UPF2. AAV8-GFP-treated floxed mice are designated WT controls in the figures. Sample sizes are provided in the figure legends.

### Assessment of liver injury

Serum alanine aminotransferase (ALT) activity was measured at days 11, 21, and 112 and reported in units per liter using kit from BioAssay Systems (Cat #: EALT-100).

### TUNEL staining and F4/80 immunohistochemistry

Frozen liver sections collected at day 21 were examined by terminal deoxynucleotidyl transferase dUTP nick-end labeling (TUNEL) and F4/80 immunohistochemistry (Cell Signaling Technology, 70076). TUNEL fluorescence was imaged together with a nuclear counterstain. F4/80 staining was used to visualize hepatic macrophages.

### Primary mouse hepatocyte isolation and Upf2 knockdown

Primary mouse hepatocytes were isolated from C57BL/6 mice by liver perfusion and collagenase digestion, as described previously^16^. The cell suspension was filtered, and hepatocytes were enriched by low-speed centrifugation and plated on collagen-coated culture plates. Cells were transfected with control or *Upf2*-targeting siRNA (Santa Cruz, sc-38226) and harvested 48 hours later for RT-qPCR. Three samples were analyzed per group.

### RNA extraction and quantitative PCR

RNA extraction and RT-qPCR were performed as described previously^16^. Total RNA was purified using the RNeasy Mini Kit (Qiagen, 74106), including on-column DNase digestion. RNA was reverse transcribed with SuperScript III First-Strand Synthesis SuperMix (Invitrogen, 11752050). Quantitative PCR was performed using Power SYBR Green PCR Master Mix (Thermo Fisher Scientific, 4368702) on a QuantStudio 7 Flex instrument. Relative expression was calculated using the 2^ΔΔCt^ method and normalized to 18S. Primers targeting the floxed Upf2 exons measured intact *Upf2* expression. Separate primer pairs quantified productive and PTC-containing isoforms of *Tra2b*, *Hnrnpl*, and *Ptbp2* and the corresponding human PTC-containing isoforms^9^. Primer sequences are provided in **Supplementary Table 6**.

### Protein extraction and immunoblotting

Protein extraction and immunoblotting followed the previously published laboratory workflow^17^. Liver lysates were prepared in LDS sample buffer, separated on 4–12% Bis-Tris gels, and transferred to membranes. Membranes were blocked and incubated with the indicated primary and appropriate secondary antibodies. β-Actin was used as a loading control. Full-length and truncated UPF2 species were distinguished by electrophoretic mobility. Antibodies documented in the earlier NMD study were anti-UPF2 (Cell Signaling Technology, 11875), anti-UPF1 (Cell Signaling Technology, 12040), anti-phospho-UPF1 (Ser1127; MilliporeSigma, 07-1016), and anti-β-actin (Cell Signaling Technology, 8457).

### RNA-seq analysis

Liver RNA-seq datasets were generated at days 11 and 21, with approximately 100 million reads per sample. Raw FASTQ quality was assessed using FastQC version 0.11.8. Adapter sequences and low-quality reads were trimmed using Trimmomatic version 0.39^18^. Filtered reads were aligned to the GRCm39 mouse reference genome, GENCODE primary assembly, using STAR version 2.7.8a^19^.

Exonic and intronic regions were defined using GENCODE mouse release M33 (gencode.vM33.primary_assembly.basic.annotation.gtf.gz). Union exon and constitutive intron annotations were generated using gtf_to_exon_saf.R and exon_saf_to_genebody_saf_and_intron_saf.R, respectively. Gene-level counts were obtained separately for these regions using uniquely mapped reads and featureCounts from Subread version 2.0.0^20^. Genes with at least two counts in at least three samples were retained. Exonic and intronic count matrices were analyzed separately using DESeq2 version 1.40.2 in R version 4.3.1^21^. Knockout samples were compared with time-matched controls. Differentially expressed genes were defined by an absolute log₂ fold change >1 and an adjusted P value <0.05. Positive fold changes indicate higher abundance in knockout livers. Raw RNA-seq data have been deposited in the NCBI Gene Expression Omnibus under accession GSE355052.

Gene Ontology enrichment analysis was performed with clusterProfiler version 4.8.3^22^. Upregulated and downregulated genes were analyzed separately. Differentially expressed genes within the top 10,000 genes ranked by DESeq2 baseMean were used as input, and all genes retained after count prefiltering were used as the background. Enrichment results for days 11 and 21 are shown in Figures 4 and 5. RNA-seq coverage tracks for *Tra2b*, *Hnrnpl*, and *Ptbp2* were displayed in Integrative Genomics Browser; each group track overlays three individual samples. The indicated alternative exons identify events associated with the PTC-containing isoforms.

Candidate identification used the day-11 comparison. Genes were required to have exon-level log₂ fold change >1 and adjusted P value <0.05, together with intron-level log₂ fold change <0.58. No intron-level P value or adjusted P value restriction was applied. Exon and intron results were matched by Ensembl gene identifier.

### Statistical analysis

Data are presented as mean ± SEM where indicated in the figure legends, and sample sizes are reported for each experiment. For the liver time-course assays, control and knockout groups were compared at each time point using unpaired t-tests as specified in the figure legends. For the primary hepatocyte and human expression assays, each target was compared between its two experimental groups. Significance is indicated as *P<0.05, **P<0.01, and ***P<0.001. RNA-seq and GO enrichment analyses used adjusted P values as described above.

## RESULTS

### Core NMD factors are markedly reduced in human alcohol-associated hepatitis

Alcohol-associated hepatitis is characterized by severe hepatocellular injury and extensive inflammation. Given the roles of NMD in RNA surveillance and the regulation of stress-responsive transcripts, we examined whether the NMD machinery is altered in human alcohol-associated hepatitis. Analysis of liver samples revealed markedly reduced protein abundance of the core NMD factors UPF1 and UPF2 in patients with alcohol-associated hepatitis compared with healthy controls (**Figure 1**). We next examined UPF1 phosphorylation, a key step in the NMD pathway. Phosphorylated UPF1 was detectable in most healthy control samples but was undetectable in the alcohol-associated hepatitis samples examined (**Figure 1**). Together, these findings demonstrate a marked reduction in core NMD machinery and are consistent with reduced hepatic NMD capacity in human alcohol-associated hepatitis.

**Figure 1.**
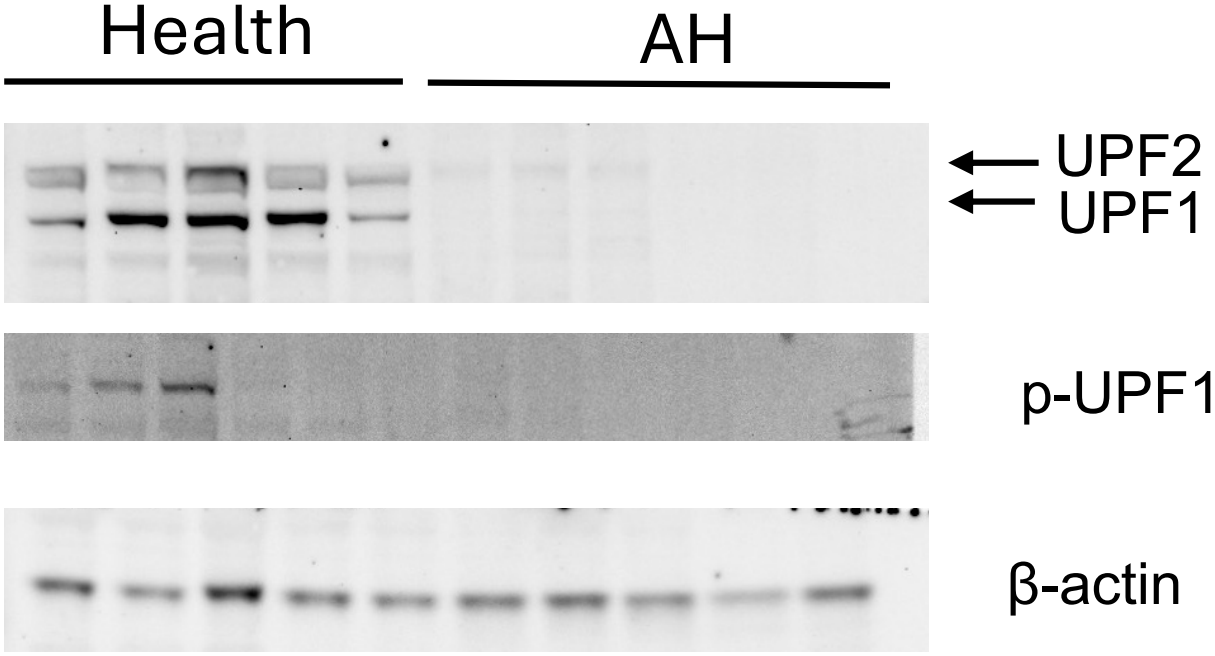
Hepatic UPF1 and UPF2 protein levels are reduced in human alcohol-associated hepatitis. Immunoblot analysis of total UPF1, UPF2, and phosphorylated UPF1 (p-UPF1) in liver tissue lysates from healthy controls (Health) and patients with alcohol-associated hepatitis (AH). Each lane represents an individual donor. β-Actin was used as a loading control.

### Hepatocyte-specific UPF2 deletion causes transient liver injury

To investigate the role of NMD in adult hepatocytes, we used the previously described *Upf2* floxed mouse line. Previous work using inducible Mx1-Cre–mediated *Upf2* deletion demonstrated severe disruption of adult liver homeostasis, with mice becoming moribund approximately three weeks after induction despite reconstitution with wild-type bone marrow^8^. Because this strategy was not restricted to hepatocytes, we examined the consequences of hepatocyte *Upf2* loss. Adult *Upf2*^fl/fl^ mice received AAV8 expressing Cre recombinase under the hepatocyte-specific thyroxine-binding globulin promoter (AAV8-TBG-Cre), with AAV8-GFP-treated mice serving as controls. Mice were examined at 11, 21, and 112 days after injection to assess the early, intermediate, and long-term consequences of hepatocyte *Upf2* deletion (**Figure 2A**).

**Figure 2.**
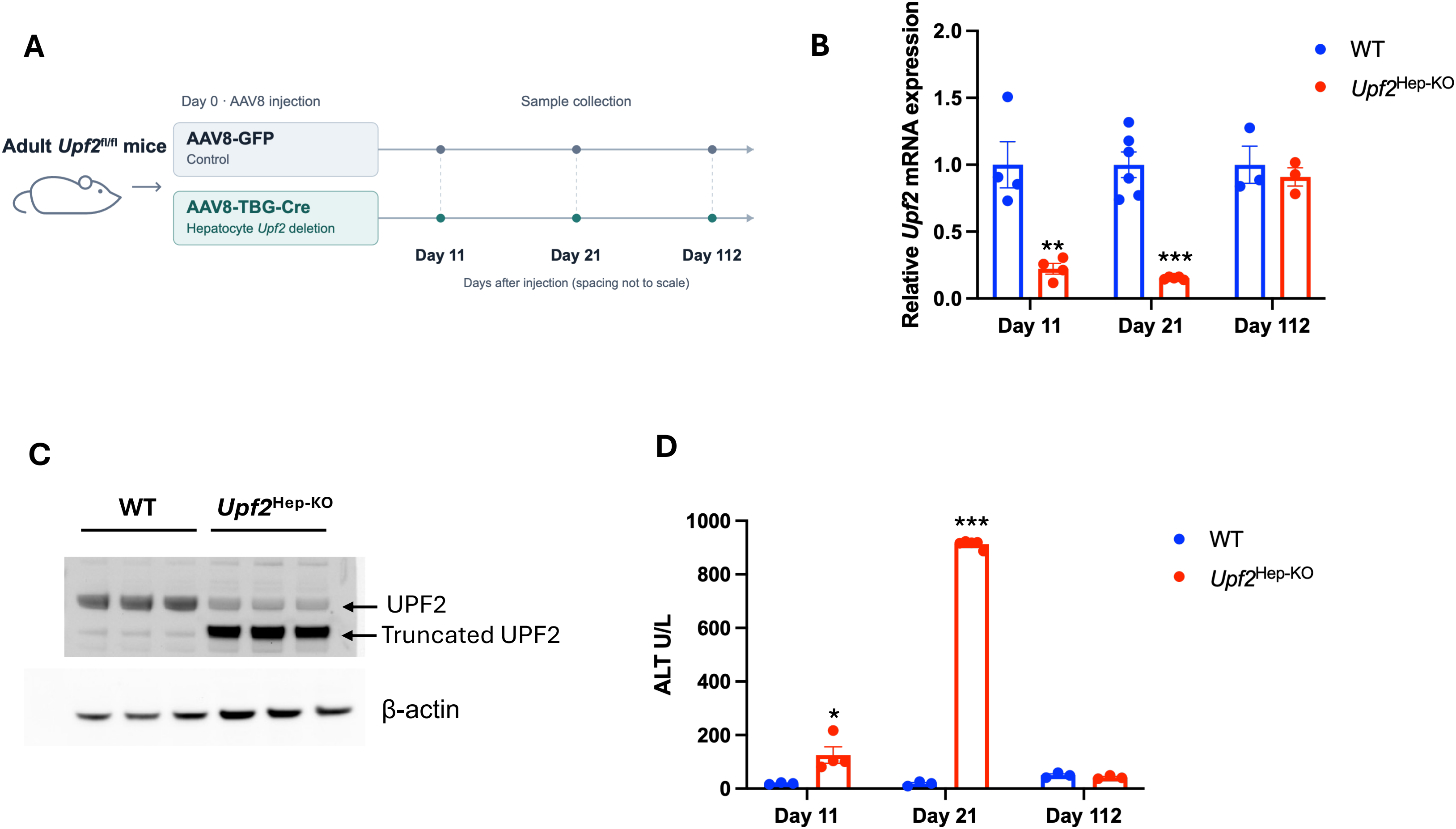
Hepatocyte-specific deletion of UPF2 induces transient liver injury. (**A**) Experimental design. Adult *Upf2*^fl/fl^ mice received AAV8-GFP (WT controls) or AAV8-TBG-Cre (*Upf2*^Hep-KO^) and were examined at 11, 21, and 112 days after injection. (**B**) Relative hepatic *Upf2* mRNA expression measured by RT-qPCR. Sample sizes for WT and *Upf2*^Hep-KO^ groups, respectively, were n = 4 and 4 at day 11, n = 6 and 5 at day 21, and n = 3 and 3 at day 112. (**C**) Western blot analysis of hepatic UPF2 and UPF1 at day 21 (n = 3 mice per group). Full-length and truncated UPF2 are indicated; β-actin served as the loading control. (**D**) Circulating alanine aminotransferase (ALT) activity. WT groups contained n = 3 mice at each time point; *Upf2*^Hep-KO^ groups contained n = 4, 5, and 3 mice at days 11, 21, and 112, respectively. Data in B and D are presented as mean ± SEM, with each dot representing an individual mouse. Statistical comparisons were performed using multiple unpaired t-tests comparing WT and *Upf2*^Hep-KO^ mice at each time point. * p < 0.05, ** p < 0.01, *** p < 0.001.

Quantitative RT-PCR using primers targeting the floxed exons revealed markedly reduced *Upf2* mRNA abundance at 11 and 21 days after AAV8-TBG-Cre administration. By 112 days, however, expression measured using these primers was no longer significantly different from that in control livers (**Figure 2B**). This recovery is consistent with a selective disadvantage of UPF2-deficient hepatocytes and a possible increase in the contribution of hepatocytes that retained intact *Upf2*. Western blot analysis of liver samples collected at 21 days confirmed a marked reduction in full-length UPF2 protein, accompanied by accumulation of a truncated UPF2 species consistent with the nonfunctional form described previously (**Figure 2C**).

Liver injury followed a corresponding temporal pattern. Serum alanine aminotransferase (ALT) activity was elevated at 11 days and increased further to approximately 900 U/L at 21 days. At 112 days, ALT activity was comparable between the Cre-treated and control groups, coinciding with the recovery of Upf2 expression (**Figure 2D**).

Together, these results demonstrate that hepatocyte-specific *Upf2* deletion in adult mice causes liver injury that intensifies between 11 and 21 days and resolves by 112 days in association with recovery of intact *Upf2* expression.

### Hepatocyte *Upf2* deficiency induces cell death, macrophage accumulation, and tissue remodeling responses

To characterize the hepatic response to hepatocyte-specific *Upf2* deletion, we first measured the expression of genes associated with tissue remodeling and inflammation by RT-qPCR at days 11, 21, and 112. Hepatic *Col1a1* and *Acta2* expression was significantly higher in knockout mice than in controls at day 21 (**Figures 3A-3B**). *Ccl2* expression increased at days 11 and 21, with the largest increase at day 21 (**Figure 3C**). *Il1b* expression also increased at day 21 (**Figure 3D**). None of these differences was statistically significant at day 112.

**Figure 3.**
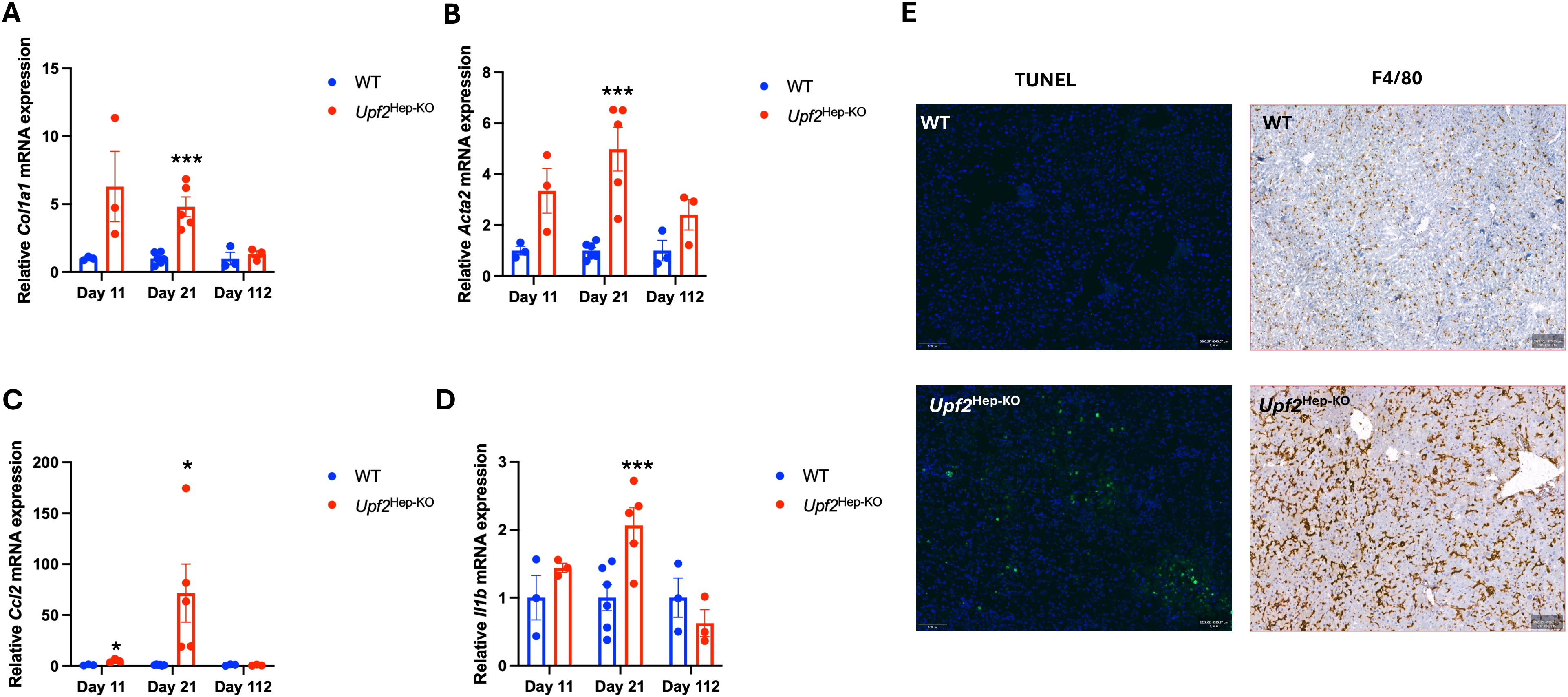
Hepatocyte-specific deletion of UPF2 induces liver inflammation and cell death. (**A–D**) Relative hepatic mRNA expression of Col1a1 (A), Acta2 (B), Ccl2 (C), and Il1b (D), measured by RT-qPCR at 11, 21, and 112 days among WT and *Upf2*^Hep-KO^ groups. Sample sizes for WT and *Upf2*^Hep-KO^ groups, respectively, were n = 3 and 3 at day 11, n = 6 and 5 at day 21, and n = 3 and 3 at day 112. Data are presented as mean ± SEM, with each dot representing an individual mouse. Statistical comparisons were performed using multiple unpaired t-tests comparing WT and *Upf2*^Hep-KO^ mice at each time point. * p < 0.05, *** p < 0.001. (**E**) Representative images of TUNEL staining (left; green, TUNEL; blue, nuclear counterstain) and F4/80 immunohistochemistry (right) in liver sections from WT and *Upf2*^Hep-KO^ mice at day 21.

We next examined liver sections collected at day 21. Knockout livers contained more TUNEL-positive cells than control livers, consistent with increased cell death (**Figure 3E, left**). Given the marked induction of *Ccl2* and the role of CCL2 in recruiting monocytes that can differentiate into hepatic macrophages, we examined macrophage accumulation by F4/80 immunohistochemistry. Knockout livers showed more extensive F4/80 staining than control livers (**Figure 3E, right**).

Together, these findings show that hepatocyte-specific *Upf2* deletion induces inflammatory and tissue remodeling genes, accompanied by increased cell death and macrophage accumulation at day 21.

### Innate immune gene induction is an early response to hepatocyte UPF2 depletion

To characterize the transcriptional response to hepatocyte *Upf2* depletion, we performed RNA sequencing of liver samples collected at 11 and 21 days after AAV8 administration. Using an absolute log2 fold change >1 and an adjusted P value <0.05, we identified 1,809 differentially expressed genes at 11 days, comprising 1,052 upregulated and 757 downregulated genes, and 5,875 differentially expressed genes at 21 days, comprising 3,260 upregulated and 2,615 downregulated genes (**Supplementary Tables 1 & 2**).

Gene Ontology analysis revealed that genes upregulated at 11 days were predominantly enriched in innate immune and antiviral responses, including response to virus and defense response to virus (**Figure 4A**). In contrast, downregulated genes at 11 days were enriched in metabolic processes, including organic hydroxy compound metabolism, steroid metabolism, and fatty acid metabolism (**Figure 4B**).

**Figure 4.**
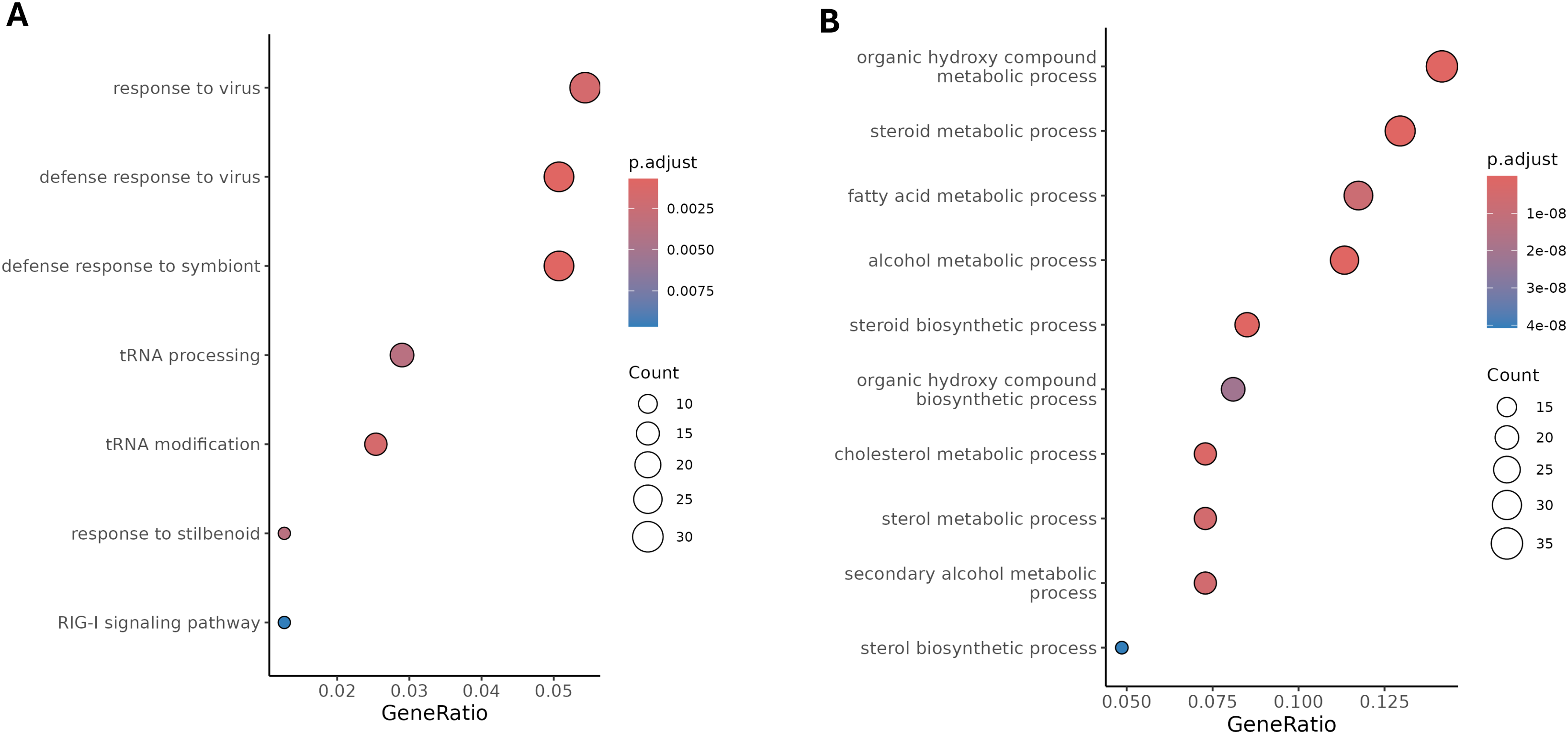
Hepatocyte-specific deletion of *Upf2* induces antiviral transcriptional responses and suppresses metabolic gene programs at day 11. Gene Ontology (GO) enrichment analysis of genes upregulated (**A**) or downregulated (**B**) in livers from *Upf2*^Hep-KO^ mice compared with WT controls at 11 days after AAV8 injection. Differentially expressed genes were defined by an absolute log_2_ fold change >1 and an adjusted P value <0.05. Dot size indicates the number of differentially expressed genes associated with each term, and dot color indicates the enrichment adjusted P value. GeneRatio represents the proportion of input genes associated with each term.

At 21 days, upregulated genes were predominantly enriched in pathways associated with RNA processing and ribosome production, including ribonucleoprotein complex biogenesis, ncRNA processing, ribosome biogenesis, and rRNA metabolic processes (**Figure 5A**). Downregulated genes remained enriched in metabolic functions characteristic of differentiated hepatocytes (**Figure 5B**). The increased representation of RNA processing and ribosome biogenesis programs at this later time point may reflect compensatory responses to NMD disruption and increased biosynthetic demands associated with tissue injury and repair.

**Figure 5.**
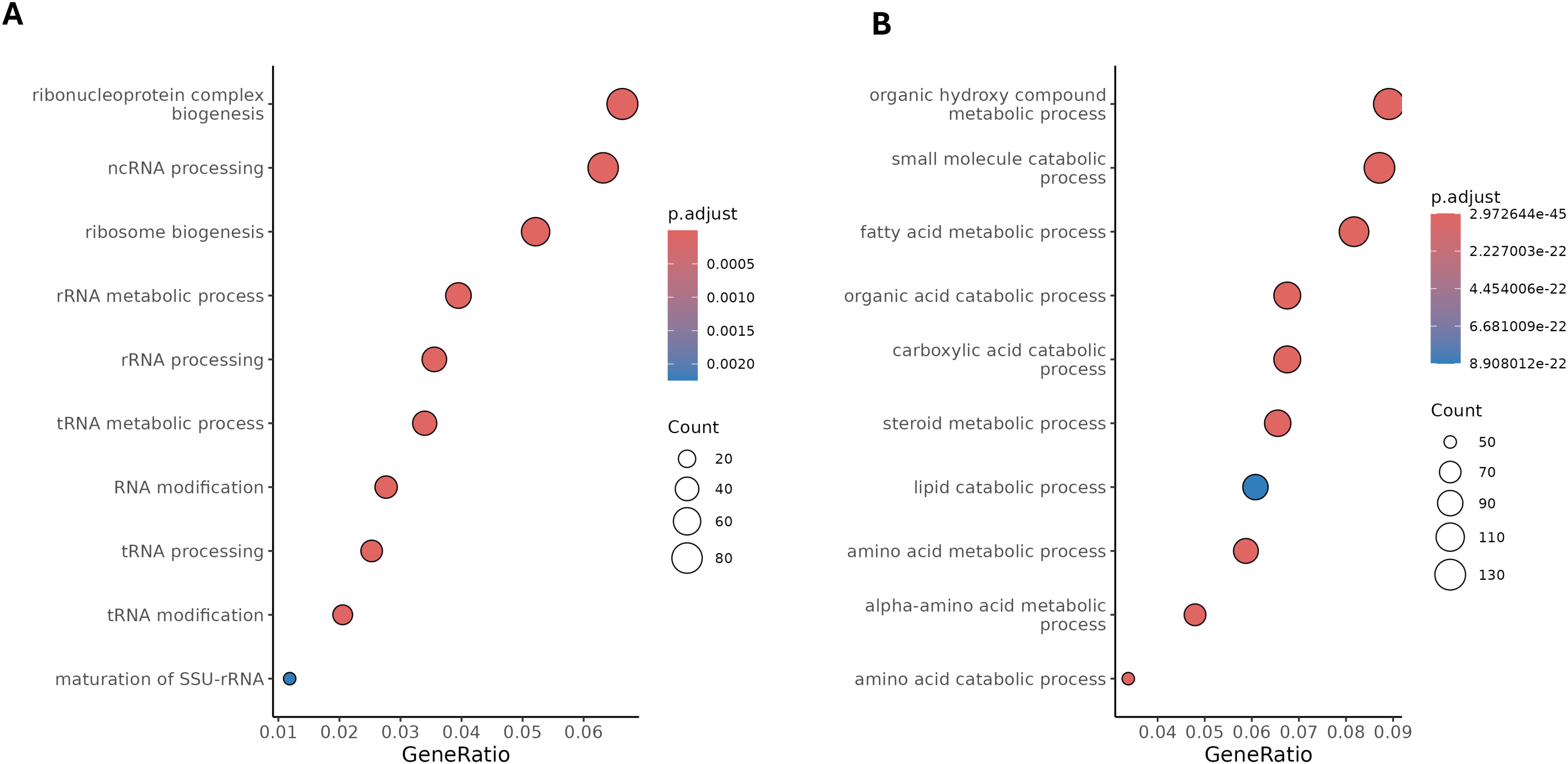
Hepatocyte-specific deletion of UPF2 induces RNA processing and ribosome biogenesis gene programs and suppresses metabolic gene programs at day 21. Gene Ontology (GO) enrichment analysis of genes upregulated (**A**) or downregulated (**B**) in livers from *Upf2*^Hep-KO^ mice compared with WT controls at 21 days after AAV8 injection. Differentially expressed genes were defined by an absolute log2 fold change >1 and an adjusted P value <0.05. Dot size indicates the number of differentially expressed genes associated with each term, and dot color indicates the enrichment adjusted P value. GeneRatio represents the proportion of input genes associated with each term.

Together, these findings identify innate immune and antiviral gene induction as a prominent early response to hepatocyte *Upf2* depletion, accompanied by suppression of hepatic metabolic programs. At the later time point, the dominant enrichment pattern shifted toward RNA processing and ribosome biogenesis in the setting of more severe liver injury.

### Hepatocyte *Upf2* depletion causes accumulation of canonical PTC-containing NMD substrates

To assess canonical NMD after hepatocyte *Upf2* deletion, we examined established PTC-containing NMD substrates of *Tra2b*, *Hnrnpl*, and *Ptbp2*^9^. RNA-seq coverage was consistent with accumulation of isoforms containing an alternative exon in *Tra2b* and *Hnrnpl* or lacking exon 10 in *Ptbp2* at days 11 and 21 (**Figures 6A–6C**). Isoform-specific RT-qPCR at day 11 confirmed increased abundance of the PTC-containing isoforms, with no significant change in the corresponding productive isoforms (**Figures 7A–7C**).

**Figure 6.**
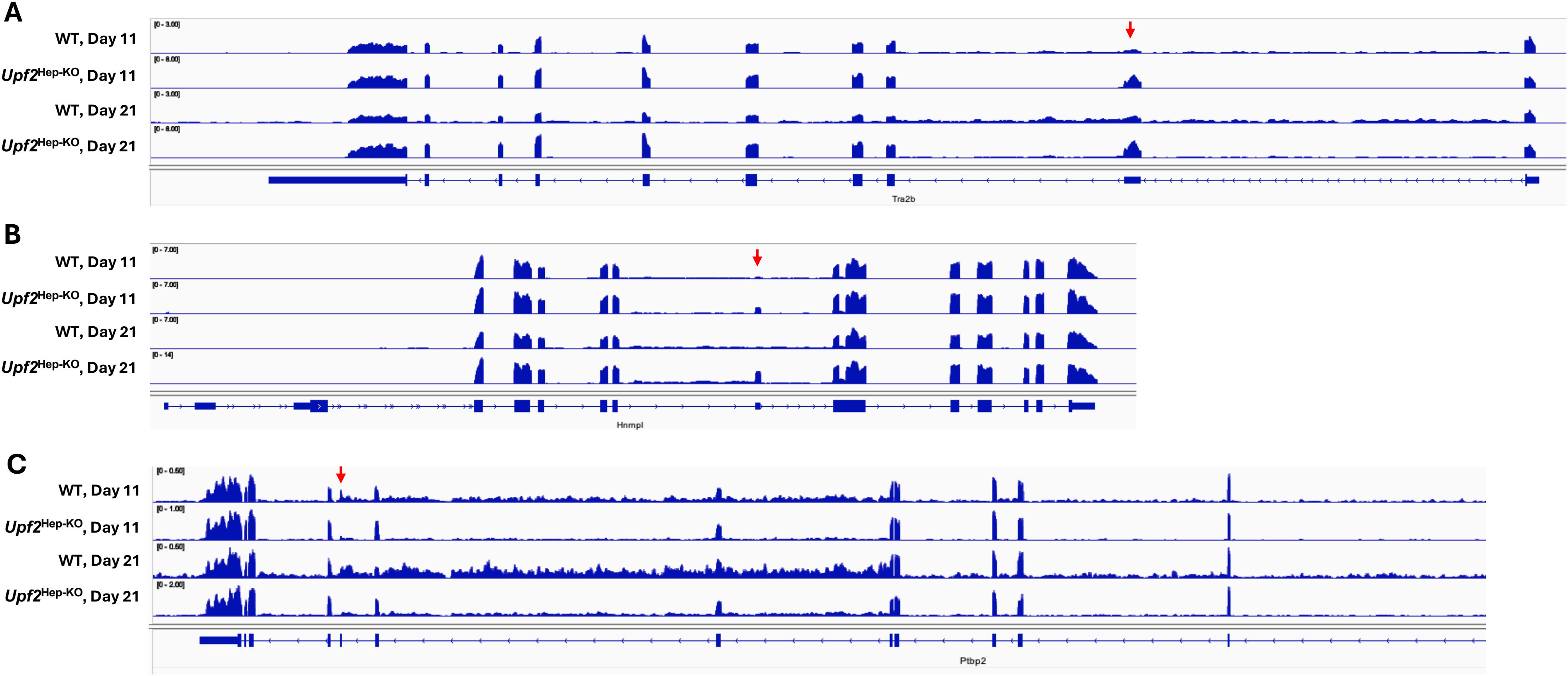
Premature termination codon (PTC)-containing NMD transcript isoforms accumulate following hepatocyte-specific deletion of UPF2. Integrative Genomics Browser (IGB) tracks showing RNA-seq read coverage for *Tra2b* (A), *Hnrnpl* (B), and *Ptbp2* (C) in livers from WT and *Upf2*^Hep-KO^ mice at 11 and 21 days after AAV8 injection. Each track overlays three individual biological samples. UPF2 deletion results in accumulation of PTC-containing isoforms containing an additional exon in Tra2b and Hnrnpl or lacking exon 10 in Ptbp2. Red arrows indicate the corresponding alternatively spliced exons.

**Figure 7.**
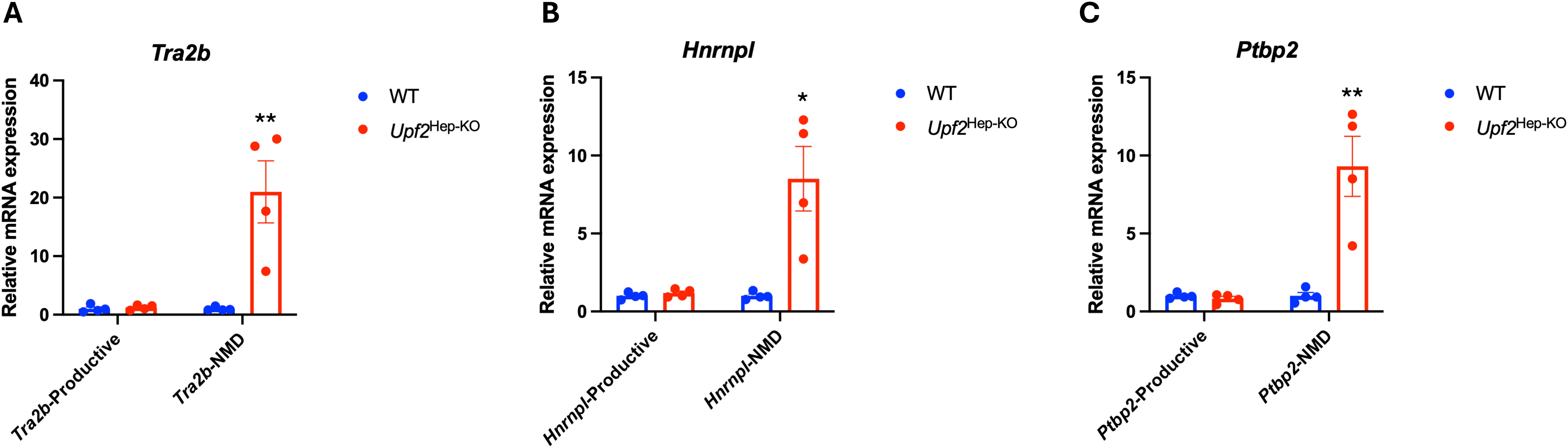
PTC-containing transcript isoforms accumulate 11 days after hepatocyte-specific *Upf2* deletion. Relative mRNA abundance of productive isoforms and isoforms containing a premature termination codon (NMD isoforms) for (**A**) *Tra2b*, (**B**) *Hnrnpl*, and (**C**) *Ptbp2* in livers from wild-type controls (WT) and hepatocyte-specific Upf2 knockout mice (*Upf2*^Hep-KO^) 11 days after AAV8 administration. NMD isoforms accumulated in knockout livers, whereas the corresponding productive isoforms did not differ significantly between groups. Bars show mean ± SEM. Each dot represents one mouse (n = 4 per group). Brackets indicate WT versus knockout comparisons for each isoform. * p < 0.05, ** p < 0.01.

### Integrated intron–exon analysis identifies candidate NMD-regulated genes

We next sought to identify endogenous transcripts whose accumulation following UPF2 depletion was consistent with post-transcriptional regulation. Our deeply sequenced datasets, comprising approximately 100 million reads per sample, enabled separate quantification of exonic and intronic RNA signals. We applied the intron–exon analysis framework used in our recent study^17^, defining union exons and union constitutive introns for gene-level quantification. In this framework, intronic reads provide an approximate measure of pre-mRNA abundance and transcriptional output, whereas exonic reads predominantly reflect mature mRNA abundance. Increased exonic expression without a comparable increase in intronic signal therefore supports a post-transcriptional contribution to RNA accumulation. Differential intron-level gene expression results at 11 and 21 days after hepatocyte-specific *Upf2* deletion are provided in **Supplementary Tables 3 & 4**, respectively.

We focused candidate identification on the 11-day dataset, when liver injury was less pronounced than at 21 days, to reduce the influence of secondary changes associated with advanced tissue damage. Candidate NMD-regulated genes were defined by significant exon-level upregulation, with log2 fold change >1 and adjusted P value <0.05, together with limited intron-level induction, defined as log2 fold change <0.58. No intron-level P value or adjusted P value restriction was applied. This effect-size threshold allowed modest intronic increases while excluding genes with intronic induction of approximately 1.5-fold or greater. Using these criteria, we identified 301 candidate NMD-regulated genes, including 259 protein-coding genes (**Supplementary Table 5**).

Inspection of the protein-coding candidates revealed several functional groups (**Table 1**). These included components of the NMD machinery itself, such as *Upf1*, *Upf2*, *Smg7*, and *Smg9*, consistent with autoregulatory feedback within the pathway^23, 24^. The increased gene-level *Upf2* signal requires distinction from the exon-specific measurements used to validate deletion. RNA sequencing captures the accumulation of the truncated *Upf2* transcript, whereas the validation primers target the deleted exons and therefore detect loss of the intact transcript. Thus, increased gene-level *Upf2* abundance is compatible with depletion of full-length UPF2 and accumulation of its truncated form^8^.

**Table 1.** Representative candidate hepatocyte NMD targets identified by intron–exon RNA-seq analysis. Selected protein-coding genes from the full candidate list are grouped by function. Candidates were identified by comparing liver RNA-seq data from *Upf2*^Hep-KO^ mice and controls 11 days after AAV8 administration. Selection required an exon-level log₂ fold change > 1, an exon-level adjusted P value < 0.05, and an intron-level log₂ fold change < 0.58. Intron-level adjusted P values are shown for reference; no intron-level P value cutoff was applied. FC, fold change; NA, adjusted P value unavailable.

| **Functional category** | **Candidate gene** | **Exon log<sub>2</sub>FC** | **Exon adjusted P** | **Intron log<sub>2</sub>FC** | **Intron adjusted P** |
|---|---|---|---|---|---|
| NMD / RNA surveillance | *Upf1* | 1.033 | 1.18e−74 | 0.485 | 1.60e−4 |
|  | *Upf2* | 1.990 | 1.43e−225 | 0.399 | 0.00523 |
|  | *Smg7* | 1.125 | 1.35e−30 | 0.032 | 0.856 |
|  | *Smg9* | 1.214 | 6.07e−44 | −0.028 | 0.908 |
| Chemokines / inflammation | *Ccl2* | 1.417 | 7.84e−4 | −0.199 | 0.896 |
|  | *Ccl7* | 2.470 | 0.00461 | −1.090 | NA |
|  | *Cxcl2* | 2.230 | 0.00122 | 0.416 | NA |
|  | *Icam1* | 1.227 | 1.18e−10 | −0.130 | 0.786 |
| Innate immunity / interferon | *Ifit2* | 1.593 | 1.79e−23 | 0.316 | 0.293 |
|  | *Rnf135* | 1.037 | 5.50e−17 | −0.396 | 0.189 |
|  | *Gvin1* | 1.087 | 5.12e−4 | 0.289 | 0.456 |
|  | *Gvin2* | 1.215 | 1.03e−4 | 0.530 | 0.128 |
| Stress signaling | *Ern1* | 1.608 | 4.55e−57 | −0.469 | 0.0528 |
|  | *Gadd45a* | 1.479 | 9.41e−4 | 0.087 | 0.947 |
|  | *Osgin1* | 2.285 | 5.30e−13 | −0.409 | 0.380 |
|  | *Ndrg1* | 1.019 | 3.42e−9 | 0.283 | 0.383 |
|  | *Rcan1* | 1.398 | 6.97e−11 | −0.351 | 0.0797 |
| RNA processing | *Rbm39* | 1.293 | 5.46e−84 | 0.386 | 0.00340 |
|  | *Hnrnph3* | 1.009 | 6.50e−30 | −0.268 | 0.0937 |
|  | *Prpf31* | 1.111 | 8.68e−28 | 0.028 | 0.939 |
|  | *Snrpa1* | 1.548 | 1.86e−69 | 0.216 | 0.240 |
|  | *Snrnp35* | 1.295 | 1.65e−18 | 0.267 | 0.418 |
| Metabolism / mitochondria | *Sirt3* | 1.691 | 2.71e−63 | 0.203 | 0.276 |
|  | *Mthfd2* | 1.015 | 1.57e−4 | 0.074 | 0.944 |
|  | *Smox* | 1.281 | 1.85e−11 | 0.334 | 0.324 |
|  | *Apoa5* | 1.041 | 3.91e−27 | −0.123 | 0.721 |
|  | *Slc25a47* | 1.627 | 7.23e−26 | 0.520 | 0.541 |

The candidate set also included stress-response genes, including *Ern1*, *Gadd45a*, and *Osgin1*. Recovery of established NMD-regulated transcripts, including NMD machinery components and stress-response targets^25–27^, provides biological support for the intron–exon selection strategy. Additional candidates included chemokine and inflammatory genes, such as *Ccl2*, *Ccl7*, *Cxcl2*, and *Icam1*, and innate immune and interferon-associated genes, including *Ifit2*, *Rnf135*, *Gvin1*, and *Gvin2*. RNA processing genes, including *Rbm39* and *Hnrnph3*, and metabolic genes, including *Sirt3*, *Mthfd2*, and *Smox*, were also represented. Together, these analyses recover established NMD-regulated transcripts and prioritize additional candidate NMD-regulated genes, including inflammatory and innate immune genes, whose accumulation following hepatocyte *Upf2* depletion is consistent with a post-transcriptional contribution.

### Partial *Upf2* depletion in primary hepatocytes induces selected inflammatory genes

To test whether selected expression changes could be reproduced in isolated hepatocytes, we transfected primary mouse hepatocytes with control or *Upf2*-targeting siRNA and measured transcript abundance by RT-qPCR 2 days later. *Upf2* mRNA fell by more than 70%. Knockdown increased *Upf1* and the candidate genes *Ccl2*, *Ccl7*, *Icam1*, *Ifit2*, *Rnf135*, *Gvin1*, *Ern1*, and *Smox* (**Figure 8**). Expression of *Cxcl9*, which encodes a chemokine and did not meet the criteria for candidate NMD regulation in the intron–exon screen, did not change significantly after Upf2 knockdown in primary mouse hepatocytes (**Figure 8**).

**Figure 8.**
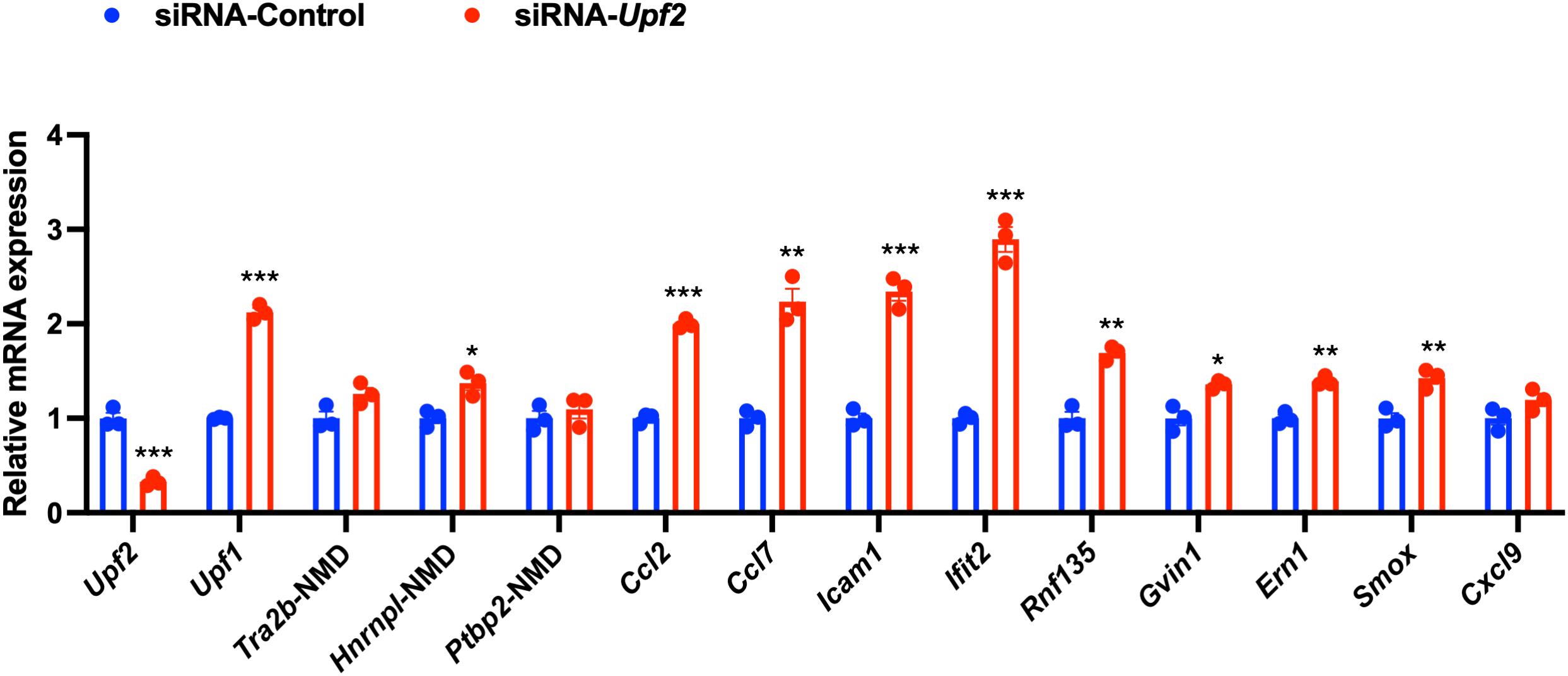
Expression of candidate NMD-regulated genes and PTC-containing transcript isoforms following *Upf2* knockdown in primary mouse hepatocytes. Relative mRNA abundance of the indicated genes and PTC-containing transcript isoforms was measured by RT-qPCR in primary mouse hepatocytes 2 days after transfection with control siRNA (siRNA-Control) or Upf2-targeting siRNA (siRNA-Upf2), n = 3 per group. Each dot represents one sample. For each target, statistical comparisons were made between the control and Upf2 siRNA groups. * P < 0.05, ** P < 0.01, *** P < 0.001.

The PTC-containing *Hnrnpl* isoform increased modestly after *Upf2* knockdown, whereas the PTC-containing *Tra2b* and *Ptbp2* isoforms did not change significantly (**Figure 8**). This response differed from the pronounced accumulation of all three PTC-containing isoforms following hepatocyte *Upf2* deletion in vivo (**Figures 6 & 7**).

These findings show that partial UPF2 depletion is sufficient to increase selected inflammatory transcripts in isolated hepatocytes. The induction of *Ccl2*, *Ccl7*, Ifit2 and *Icam1* identifies a potential hepatocyte contribution to the inflammatory response observed in vivo.

### Human alcohol-associated hepatitis shows inflammatory gene induction and variable changes in PTC-containing NMD substrates

To examine whether the candidate gene responses extended to human disease, we measured their expression together with established PTC-containing NMD substrates in liver samples from healthy individuals and patients with alcohol-associated hepatitis. CCL2 and ICAM1 mRNA abundance was significantly higher in alcohol-associated hepatitis. IFIT2 showed a larger mean increase but substantial interindividual variability, including one sample with approximately 26-fold expression relative to the control mean (P = 0.069). SMOX expression was also significantly increased, whereas ERN1, RNF135, UPF1, and UPF2 mRNA abundance did not differ significantly. The PTC-containing TRA2B and PTBP2 isoforms increased modestly, whereas the PTC-containing HNRNPL isoform decreased (**Figure 9**). Thus, the human samples showed prominent induction of selected inflammatory and metabolic candidate genes, accompanied by modest and variable changes in the examined PTC-containing NMD substrates. Increased CCL2, ICAM1, and IFIT2 expression was shared by human disease and cultured hepatocytes after partial UPF2 depletion.

**Figure 9.**
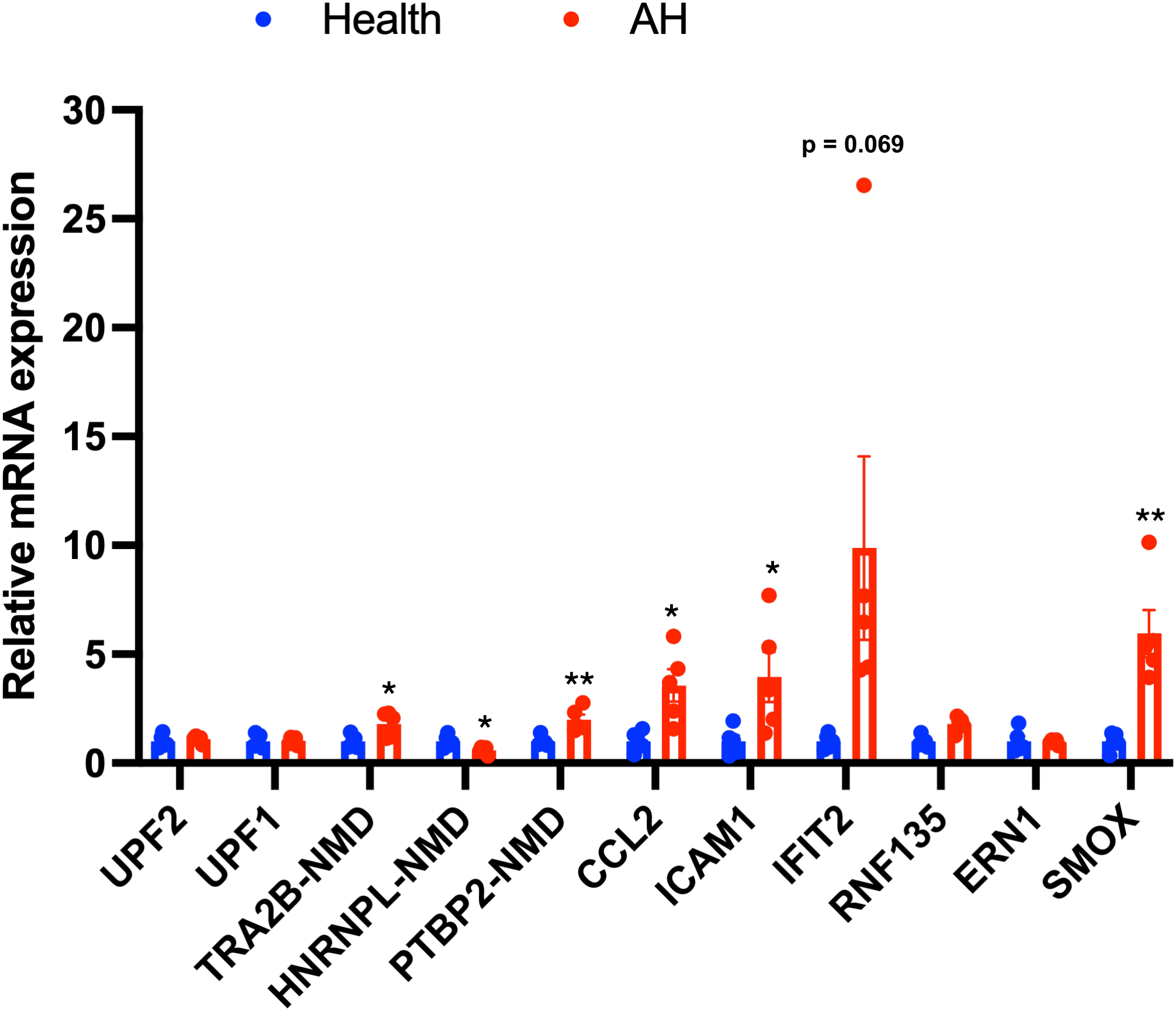
Expression of candidate NMD-regulated genes and PTC-containing transcript isoforms in human alcohol-associated hepatitis. Relative mRNA abundance of the indicated genes and PTC-containing transcript isoforms was measured by RT-qPCR in liver samples from healthy individuals (Health) and patients with alcohol-associated hepatitis (AH), n = 5 per group (10 individuals in total). The expanded analysis includes IFIT2, ERN1, and SMOX. Each dot represents one individual. For each target, statistical comparisons were made between the healthy and AH groups. * P < 0.05, ** P < 0.01. The exact P value for IFIT2 is indicated (P = 0.069).

## DISCUSSION

We found that hepatic UPF1 and UPF2 protein levels were reduced in human alcohol-associated hepatitis. In mice, hepatocyte-specific *Upf2* deletion caused transient liver injury, cell death, and macrophage accumulation, with innate immune gene induction evident at day 11. Intron–exon analysis recovered established NMD-regulated transcripts and prioritized candidate genes involved in inflammation, stress responses, and metabolism. Partial *Upf2* knockdown in primary hepatocytes reproduced selected inflammatory responses, including increases in *Ccl2* and *Icam1*, whose human counterparts were also elevated in alcohol-associated hepatitis. The expanded human analysis also revealed increased SMOX expression and a variable upward trend in IFIT2, extending the observed responses beyond chemokine and adhesion genes.

Although NMD is essential for tissue homeostasis, its regulation and functional consequences in chronic liver disease remain incompletely understood. Our previous study provided evidence of reduced NMD capacity during fatty liver progression, including diminished UPF1 phosphorylation in mice with diet-induced steatohepatitis^17^. The present findings extend this observation to human alcohol-associated hepatitis, in which UPF1 and UPF2 protein abundance was markedly reduced and phosphorylated UPF1 was undetectable in the samples examined. These observations raise the possibility that reduced NMD capacity is a shared feature of chronic inflammatory liver disease across different etiologies.

Our findings support a model in which NMD-regulated transcripts differ in their responsiveness to reduced pathway capacity. Inflammatory and innate immune candidates, including CCL2, ICAM1, and IFIT2, may respond to partial NMD suppression, whereas established stress-response targets and NMD machinery transcripts may show intermediate responsiveness. Canonical PTC-containing substrates may require more profound NMD disruption for pronounced accumulation, consistent with their marked increases after hepatocyte *Upf2* deletion but smaller and variable changes following partial depletion or in human disease. This proposed hierarchy suggests that selected inflammatory transcripts could provide more sensitive indicators of reduced NMD capacity than conventional PTC-containing substrates or engineered reporters, which primarily assess core RNA surveillance. However, these response thresholds remain to be established, and the contribution of impaired NMD to inflammatory transcript induction in disease must be distinguished from transcriptional activation and other regulatory mechanisms.

The induction of inflammatory mediators provides a potential connection between hepatocyte NMD disruption and macrophage accumulation. CCL2 and CCL7 promote monocyte recruitment^28^, whereas ICAM1 participates in leukocyte adhesion and interactions within inflamed tissues^14^. Their induction in isolated hepatocytes supports a hepatocyte contribution to the inflammatory response observed in UPF2-deficient livers. Reduced control of these transcripts could amplify communication between injured hepatocytes and immune cells, potentially sustaining inflammation alongside hepatocyte death. However, the present data do not establish that these mediators are necessary for macrophage accumulation or liver injury. Likewise, their induction in human disease may reflect both increased transcription and altered RNA turnover. Testing their contribution will require targeted intervention in the relevant recruitment and adhesion pathways.

Our intron–exon analysis offers a complementary approach to identifying endogenous transcripts affected by UPF2 depletion. Recovery of NMD machinery components, including *Upf1*, *Smg7*, and *Smg9*, together with established stress-response targets, provides biological support for the candidate selection strategy. The additional representation of inflammatory, innate immune, RNA processing, and metabolic genes suggests that hepatocyte NMD influences a broader range of functions than canonical transcript surveillance alone. The approach can be applied to other systems with sufficiently informative intronic coverage, but the resulting genes should be considered candidates for post-transcriptional regulation rather than confirmed direct NMD substrates.

Several limitations should be considered. Intronic abundance is an approximation of pre-mRNA abundance and can be influenced by splicing, intron retention, and RNA processing kinetics. Exonic reads also contain contributions from unprocessed transcripts^29^. Moreover, genes regulated simultaneously through transcription and RNA stability may not satisfy our selection criteria, making the approach less informative in chronic disease settings with overlapping regulatory responses. Whole-liver sequencing introduces additional uncertainty because hepatocyte injury and immune cell accumulation alter tissue composition. Focusing on the earlier time point reduces, but does not eliminate, these effects. Direct RNA turnover measurements, UPF2 rescue, and transcript-specific analyses will be needed to establish the mechanism of regulation for individual candidates.

Overall, our findings identify hepatocyte NMD as a restraint on inflammatory gene expression and suggest that reduced NMD capacity may contribute to the inflammatory environment of alcohol-associated hepatitis. The shared induction of CCL2 and ICAM1 and the variable responses of individual PTC-containing NMD substrates underscore the value of assessing both established substrates and candidate endogenous targets.

## TABLE LEGEND

**Supplementary Table 1. Exon-level differential gene expression at day 11.**

RNA-seq comparison of livers from hepatocyte-specific Upf2 knockout mice and controls 11 days after AAV8 administration. Using an absolute log₂ fold change > 1 and an adjusted P value < 0.05, 1,809 genes were differentially expressed (1,052 upregulated and 757 downregulated).

**Supplementary Table 2. Exon-level differential gene expression at day 21.**

RNA-seq comparison of livers from hepatocyte-specific Upf2 knockout mice and controls 21 days after AAV8 administration. Using an absolute log₂ fold change > 1 and an adjusted P value < 0.05, 5,875 genes were differentially expressed (3,260 upregulated and 2,615 downregulated).

**Supplementary Table 3. Intron-level differential gene expression at day 11.**

Gene-level differential expression results based on RNA-seq reads assigned to union constitutive introns in livers from hepatocyte-specific Upf2 knockout mice and controls 11 days after AAV8 administration.

**Supplementary Table 4. Intron-level differential gene expression at day 21.**

Gene-level differential expression results based on RNA-seq reads assigned to union constitutive introns in livers from hepatocyte-specific Upf2 knockout mice and controls 21 days after AAV8 administration.

**Supplementary Table 5. Candidate NMD-regulated genes identified by integrated intron–exon analysis.**

The analysis compared livers from hepatocyte-specific Upf2 knockout mice and controls 11 days after AAV8 administration. Candidate selection required an exon-level log₂ fold change > 1, an exon-level adjusted P value < 0.05, and an intron-level log₂ fold change < 0.58. No intron-level P value cutoff was applied. The full list comprises 301 candidate genes, including 259 protein-coding genes.

**Supplementary Table 6. Primers used for quantitative real-time PCR in this study.**

## AUTHOR CONTRIBUTIONS

M.E.J.-V. and S.T. performed experiments and analyzed the data. S.T. performed the bioinformatic analyses. B.J.P. and Z.S. coordinated human liver specimen collection. M.E.J.-V., S.T., and X.R. wrote the manuscript. X.R. conceived and supervised the study. All authors reviewed and approved the final manuscript.

